# Adaptive cortical encoding of degraded naturalistic speech under simulated hearing loss

**DOI:** 10.64898/2026.12.06.771707

**Authors:** Arkan Al-Zubaidi, Jochem W. Rieger

**Affiliations:** Applied Neurocognitive Psychology Lab and Cluster of Excellence Hearing4all, University of Oldenburg, Oldenburg, 26129 Niedersachsen, Germany

**Keywords:** simulated hearing loss, naturalistic speech, voxel-wise Spectro-temporal receptive field model, Temporal lobe, fMRI

## Abstract

Little is known about how the auditory cortex (AC) dynamically adapts to frequency-specific acoustic degradation during naturalistic listening. Although previous research has manipulated speech intelligibility via background noise or broad filtering, the representation of frequency-specific gain changes associated with realistic hearing-loss profiles in the human AC remains poorly understood. In this fMRI study, we used voxel-wise spectrotemporal receptive field (VWSTRF) estimation to characterize AC responses and sensitivity to acoustic features (Mel-frequency spectrogram [MFS]) across AC areas during continuous listening to the German audio-described movie ’Forrest Gump’ under clear conditions and two levels of simulated hearing loss (SHL) with distinct loss profiles. VWSTRF models successfully predicted BOLD responses in the AC, especially in Heschl’s gyrus and the planum temporale. We observed that spectrotemporal sensitivities changed in a complex way with SHL. In Heschl’s gyrus, voxel-wise encoding model prediction accuracy (*r*) increased by +23% during severe degradation, driven by a compensatory gain increase (Δβ=+0.18) at low frequencies (100–1000 Hz), where acoustic attenuation was milder. This indicates a compensatory increase in sensitivity below 1 kHz, which is important for speech comprehension. Conversely, encoding weight decreased at high frequencies (4–8 kHz), where degradation was severe, supporting the notion that the neuronal population acts more like passive filters in this range, which is less relevant for speech comprehension. In conclusion, the present study shows that the spectrotemporal sensitivities of neural ensembles undergo rapid, adaptive changes that reflect compensatory neural mechanisms as participants listen to continuous speech in natural environments with varying SHL profiles.

**Significance Statement:** Hearing loss affects 25% of adults over 60, yet we lack understanding of how the brain adapts when speech becomes degraded. Using naturalistic movie stimuli and brain imaging, we show that the auditory cortex reorganizes its frequency sensitivity under simulated hearing loss: core regions enhance encoding of low-frequency speech cues, while higher brain areas flexibly adjust their tuning. Surprisingly, stronger brain responses during degraded listening coincided with worse comprehension and greater effort, not better understanding. This suggests that increased neural activity reflects compensatory struggle rather than successful perception. These findings challenge assumptions underlying current hearing rehabilitation and suggest that measuring specific patterns of brain activity, not just overall response strength, could guide personalized interventions for hearing-impaired individuals.

## 1. Introduction

Age-related hearing loss affects approximately 25% of adults aged 60 and older (WHO, 2026). Elucidating how the auditory cortex (AC) dynamically encodes continuous naturalistic speech under degraded acoustic conditions is essential for mapping the neural architecture of speech comprehension and informing hearing restoration strategies.

Speech perception relies on hierarchical cortical networks that transform complex spectrotemporal acoustic streams into linguistic representations (Bornkessel-Schlesewsky et al., 2015; Poeppel et al., 2012). In auditory regions, including Heschl’s gyrus (HG), planum temporale (PT), and superior temporal gyrus (STG), neural populations encode the spectrotemporal fine structure (Holdgraf et al., 2017; Hullett et al., 2016). Voxel-wise encoding models (VWEMs) using Logarithmic Mel-frequency spectrograms (MFS) reliably predict BOLD responses across these AC during naturalistic listening (Chi et al., 2005; De Heer et al., 2017; Huth, De Heer, et al., 2016; Kell et al., 2018). Because MFS feature spaces capture the logarithmic frequency resolution of the human auditory periphery (Stevens et al., 1937), they provide an optimal baseline for modeling shifts in cortical sensitivity under sensory degradation.

Crucially, most speech neuroimaging studies have relied on highly intelligible speech, generic background noise, or unphysiological filters that do not capture physiologically realistic models of sensorineural hearing loss. Standardized audiometric configurations (e.g., (Bisgaard et al., 2010) preserve low-frequency audibility while degrading high-frequency details (Apoux & Bacon, 2004), thereby reproducing the clinical pattern in which voice presence remains detectable while phonemic clarity is lost (Turner & Cummings, 1999).

Critically, speech comprehension under these realistic loss profiles does not scale linearly with audibility loss (Lorenzi et al., 2006), pointing to a fundamental dissociation between sensory input and perceptual outcome that encoding models have yet to resolve.

Acoustic evidence shows that the low-frequency temporal envelope remains a robust cue for speech recognition despite spectral loss (Rosen, 1992; Shannon et al., 1995), and that cortical tracking of these modulations persists under challenging listening conditions (Ding & Simon, 2014; Peelle et al., 2013), suggesting that the auditory system compensates for spectral loss by relying more on low-frequency temporal cues.

However, neural engagement with degraded speech is modulated by perceptual effort rather than acoustic clarity alone (Peelle, 2018; Pichora-Fuller et al., 2016). Heightened auditory BOLD under noise reflects effortful struggle rather than semantic success (Wild et al., 2012). Human ECoG shows that prior exposure to clear lexical speech rapidly updates STRFs in the STG during degraded lexical listing (Holdgraf et al., 2016), while fMRI reveals that clear sublexical cues enhance BOLD in HG and PT during degraded sublexical processing (Al-Zubaidi et al., 2022). Together, these findings demonstrate a fundamental dissociation between cortical encoding responses and behavioral comprehension under acoustic uncertainty.

Beyond core auditory areas, speech processing recruits higher-order temporal regions along the ventral processing stream that extract abstract phonemic and semantic representations (DeWitt & Rauschecker, 2012; Hickok & Poeppel, 2007). Because core regions (HG, PT) and higher-order association areas (STG) differ in their reliance on spectrotemporal detail versus abstract-linguistic structure (Hausfeld et al., 2024; Santoro et al., 2014), degradation may not affect encoding uniformly across the hierarchy (Davis & Johnsrude, 2003; Wild et al., 2012). We reasoned that core regions respond to degradation by dynamically re-weighting sensory gain toward intact low-frequency envelopes, whereas higher-order regions may primarily reflect a differential reorganization of feature tuning along the auditory hierarchy.

To address these questions, 30 normal-hearing participants listened to continuous naturalistic speech under clear, mild, and severe simulated hearing loss (SHL) conditions while we measured fMRI and behavioral comprehension concurrently. Crucially, we extracted MFS features exclusively from the clear stimulus baseline and used them with VWEM to predict BOLD responses across all three conditions.

We tested three specific hypotheses: (H1) Cortical encoding under severe acoustic degradation shifts sensitivity toward preserved low-frequency temporal envelope features. (H2) Encoding prediction accuracy and behavioral comprehension dissociate under degradation, with heightened cortical activity tracking indexing effortful perceptual struggle rather than semantic success. (H3) Frequency-specific encoding changes would differ hierarchically across core versus higher-order auditory regions.

## 2. Materials and Methods

### 2.1. Participants

We recruited 35 right-handed, native German-speaking volunteers from the local university community. All reported normal hearing with no permanent or current temporary impairments and no known history of neurological disorders. Self-reported normal hearing was verified by clinical pure-tone audiometry (AT900, Auritec, Hamburg, Germany). None of the participants had hearing thresholds exceeding 20 dB HL, and there was no more than a 10 dB difference in hearing threshold between the two ears at any octave frequency between 125 Hz and 10 kHz. In addition, general cognitive abilities were assessed with the Montreal Cognitive Assessment. MoCA scores range from 0 to 30, with higher scores indicating better cognitive performance. All participants had MoCA scores of 26 or higher (mean = 28.37, SD = ±1.25, range = 26-30). All participants provided written informed consent in accordance with the recommendations of the Declaration of Helsinki before participation and received a small financial compensation. The ethics committee of the Carl von Ossietzky Universität Oldenburg approved all procedures (Drs.EK/2020/021-01). Due to incomplete data, five participants were excluded from all subsequent analyses. This reduced the number of participants included in the analysis to thirty (aged 20-32 years, mean age 24.8 years, including 16 males).

### 2.2. Stimulus material and simulated hearing loss

The auditory stimulus material consisted of *one clear* and *two degraded* naturalistic stimuli. The participants listened to the soundtrack of the audio-only version of the movie “Forrest Gump” as a clear naturalistic stimulus (CS; Hanke et al., 2014). The dubbed German soundtrack was supplemented with a German audio description and added narration of the visual impression, designed for individuals who are visually impaired. The soundtrack features a diverse range of dialogues with various voices and content, as well as background noise and a unique narrative. The total length of the movie is 2 hours, divided into eight segments, each ranging from 11 to 18 minutes, with an average length of 15 minutes. Further details of the audio preprocessing can be found in (Hanke et al., 2014).

To build two types of degraded naturalistic stimuli, the movie’s soundtracks were adjusted by hearing loss simulators (HörTech 2009), with two audiograms chosen from the set of standard audiograms (Bisgaard et al., 2010; Figure 1). One with mild degradation (S2, steep sloping) and one with severe degradation (N4, moderately sloping) at higher frequencies. Precisely, in the S2 audiogram profile, frequencies below 2 kHz show threshold elevations of 35 dB HL, followed by a steep increase to 95 dB HL at higher frequencies. In the N4 audiogram, the low frequencies below 1 kHz show threshold elevations of 55 dB HL, followed by a flat fall-off to 80 dB HL at higher frequencies. Based on the audiograms’ perceptual impact (confirmed in pilot testing) and the reduction in speech-relevant low-frequency energy (<1 kHz), we refer to the S2 profile as ’mild degradation’ (MD) and the N4 profile as ’severe degradation’ (SD), even though S2 exhibits steeper high-frequency loss (Figure 2A).

**Figure 1:**
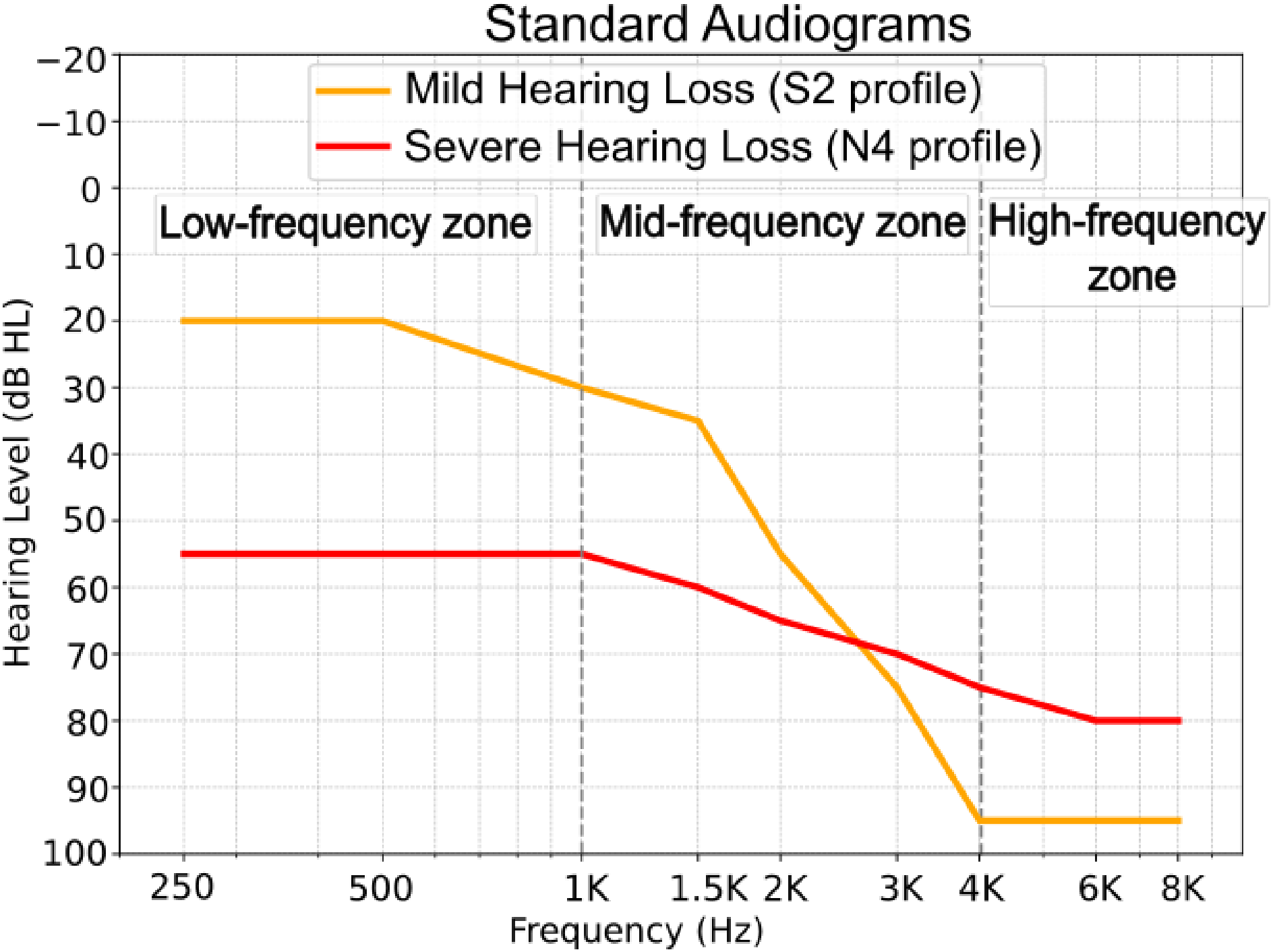
Standardized audiometric profiles used for hearing loss simulation. Audiograms representing two levels of sensorineural hearing impairment from Bisgaard et al. (2010): mild hearing loss (S2 profile, orange line; steep high-frequency sloping with 35 dB HL loss below 2 kHz rising to 95 dB HL loss at higher frequencies) and severe hearing loss (N4 profile, red line; moderately sloping with 55 dB HL low-frequency loss extending to 80 dB HL loss at higher frequencies). Frequency (kHz) is plotted against pure-tone hearing threshold elevation (dB HL) relative to normal hearing (0 dB HL).

**Figure 2:**
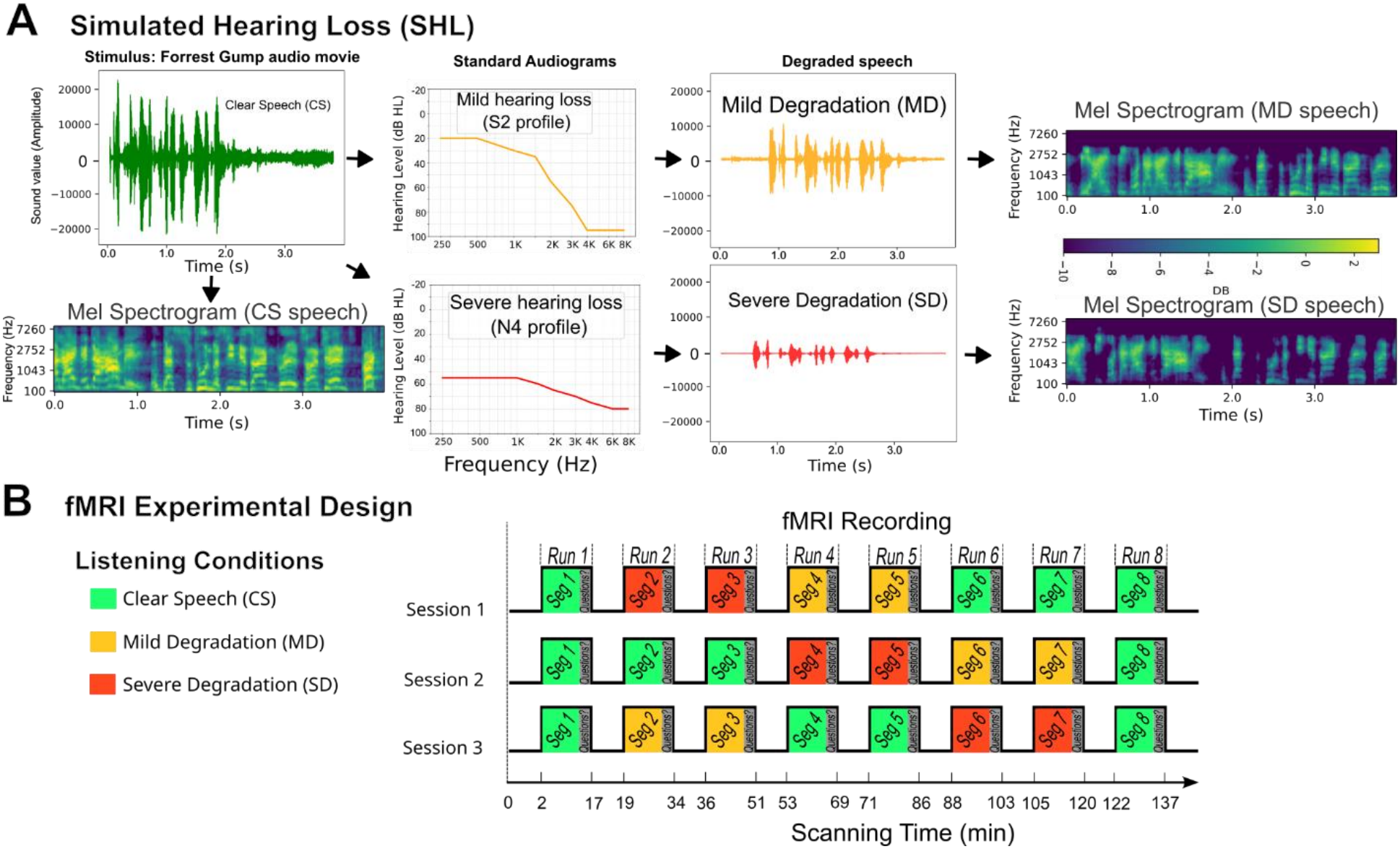
Naturalistic stimulus degradation and fMRI experimental paradigm. (A) Simulated hearing-loss stimuli were created by processing clear continuous speech from the audio-described movie *Forest Gump* (CS) through hearing-loss simulators (HörTech) calibrated to standard S2 profile (mild hearing loss) and N4 profile (severe hearing loss) audiograms. At the end, two categories of degraded naturalistic stimuli reflecting hearing loss were created. (B) Experimental design across three fMRI scanning sessions per participant. In each session, participants listened to a full movie presented in eight chronological segments (runs 2-7 presented across all degradation levels in counterbalanced order). Following each segment, participants completed behavioral assessments of narrative comprehension and subjective listening effort.

### 2.3. Experimental design

Prior to the initial MRI scan, participants completed a demographic questionnaire and indicated their familiarity with the film ’Forrest Gump’. During the scan, participants were instructed to remain still and listen attentively to the movie.

Data acquisition took place over three sessions per participant (Figure 2B), with at least five days between each session. For some participants, recording sessions were spread over several weeks. The order of recording sessions was not consistent across participants and was chosen randomly.

At the start of each session, we acquired structural images. Then, participants performed an auditory volume calibration with multiple 30-second clear speech (CS) stimulus snippets to establish their individual comfortable listening level. Once established, this volume level remained fixed across all functional runs within the session.

During each session, participants listened to the whole movie in eight runs, i.e., eight segments. The segments were presented chronologically but at different levels of listening degradation. The first and last segments were always CS. In between, there were two repetitions of CS, mild degradation (MD), and severe degradation (SD) each (Figure 2B). Following each movie segment, participants completed behavioral assessments. Subjective listening effort was rated on a 4-point Likert scale ranging from 1 (low/easy) to 4 (high/hard). Because a protocol addition was implemented after initial data collection, effort ratings were obtained from a subset of participants (n=20 of 30). To assess narrative comprehension, participants answered two multiple-choice questions regarding the preceding segments’ content, followed by a self-reported speech comprehension rating on a 4-point scale ranging from 1 (very poor) to 4 (very good). Participants responded by pressing a button on a four-button response board with their right hand. The scanner paused after each speech perception question, during which participants were asked about their condition and whether they wished to proceed. If the response was positive, we initiated the next run.

After completing the three sessions, we sorted each participant’s BOLD response for segments 2 to 7 by stimulus listening condition (CS, MD, and SD). We used Logarithmic Mel-frequency spectrogram (MFS) features of the CS condition to predict BOLD responses in each listening condition, using voxel-wise encoding models. For further details, please refer to sections 2.7 and 2.8.

The task was performed using Presentation® software (Version 18.0, Neurobehavioral Systems, Inc., Berkeley, CA, http://www.neurobs.com/). The stimuli were presented and synchronized with the MR functional sequences. Participants viewed the questions on a screen via a projector (DATAPixx2, VPixx Technologies Inc.) after each listening condition, which was visible through a mirror attached to the head coil. Audio stimuli were produced using a USB audio interface (UA-25EX, Roland Corporation, Hamamatsu, Japan), amplified via a stereo amplifier (A-9510, Onkyo Corporation, Osaka, Japan), and delivered through MRI-compatible in-earphones (S14, Sensimetrics Corporation, Gloucester, MA). Participants also wore MRI-compatible over-ear headphones (Opto Active, Optoacoustic Ltd., Israel) with active noise canceling enabled to attenuate scanner background noise. Participant responses were recorded using an MRI-compatible four-button response pad operated with their right hand (Current Designs, Philadelphia, PA, USA, http://www.curdes.com/).

### 2.4. MRI data acquisition

The MRI data were acquired using a 3T MRI system (MAGNETOM Prisma, Siemens Healthcare, Erlangen, Germany) and a 20-channel head coil. T2*-weighted gradient echo planar imaging volumes with BOLD contrast were obtained in each functional run (repetition time [TR] = 850 ms; echo time [TE]= 30 ms; flip angle α = 62°; voxel size = 2.5 x 2.5 x 2.5 mm³; field of view [FoV] = 192 mm). Functional volumes were acquired through 48 axial slices using multiband acquisition sequences with a factor of 4, providing complete coverage of the cerebral cortex and cerebellum. Additionally, a high-resolution T1-weighted structural image was acquired through 224 sagittal slices using an MPRAGE sequence (TR = 2000 ms; TE = 2.07 ms; inversion time [TI] = 952 ms; flip angle α = 9°; voxel size = 0.75 x 0.75 x 0.75 mm³; FoV = 240 mm), and gradient field maps were additionally obtained from each participant.

### 2.5. fMRI preprocessing

Structural and functional MRI data were preprocessed using fMRIPrep v23.1.3 (Esteban et al., 2019), which is based on Nipype 1.8.6 (Gorgolewski et al., 2011). Functional data preprocessing included spatial realignment to correct head motion, slice-timing correction, spatial co-registration with anatomical data, and normalization to the MNI152NLin6Asym space with resampling to isotropic 2 mm voxels. Additional details are provided below.

The T1-weighted image was corrected for intensity non-uniformity (INU) using N4BiasFieldCorrection (Tustison et al., 2010). This corrected image was used as the T1w-reference throughout the workflow. The T1w-reference was then skull-stripped using ANTsBrainExtraction.sh (ANTs 2.2.0) with OASIS as the target template. The brain surfaces were reconstructed using recon-all (Dale et al., 1999, FreeSurfer 7.3.2). The previously estimated brain mask was refined using a custom variation of the method to reconcile ANTs-derived and FreeSurfer 7.3.2-derived segmentations of the cortical gray matter of Mindboggle (Klein et al., 2017). Spatial normalization was performed using antsRegistration (Avants et al., 2008) to the International Consortium of Brain Mapping (ICBM) 152 Nonlinear Asymmetrical template version NLin6Asym (Grabner et al., 2006). The brain-extracted T1w volume and template were used for the registration. Brain tissue segmentation of cerebrospinal fluid (CSF), white matter (WM), and gray matter (GM) was performed on the brain-extracted T1-weighted (T1w) image using fast (Zhang et al., 2001, FSL 5.0.9).

The following preprocessing was carried out for each participant across three sessions, resulting in a total of 24 fMRI runs per participant, except for participants 01 and 02, who had 21 and 23 runs, respectively. First, a reference volume and its skull-stripped version were generated by aligning and averaging the single-band reference (SBRef). The fMRI reference was then co-registered to the T1w reference using bbregister (FreeSurfer), which implements boundary-based registration (Greve & Fischl, 2009). Co-registration was configured with six degrees of freedom. Head-motion parameters concerning the fMRI reference, such as transformation matrices and six corresponding rotation and translation parameters, were estimated before any spatiotemporal filtering using mcflirt (FSL, Jenkinson et al., 2002). BOLD runs were slice-time corrected using 3dTshift from AFNI (Cox & Hyde, 1997). Head-motion parameters, co-registration transforms, and spatial normalization to the MNI152NLin6Asym template were concatenated into a single composite transform. The fMRI time series were then resampled directly into MNI152NLin6Asym standard space at an isotropic voxel size of 2×2×2 mm³. Resampling was performed using antsApplyTransforms (ANTs), configured with Lanczos interpolation to minimize the smoothing effects of other kernels (Lanczos, 1964). The fMRIPrep functional processing workflow extensively used Nilearn. For more information on the pipeline, please refer to the fMRIPrep v23.1.3 workflow documentation (https://fmriprep.org/en/23.1.3/usage.html ).

Furthermore, the following preprocessing steps were implemented using Nilearn’s clean function. The voxel time series of preprocessed functional data in the MNI152NLin6Asym space were high- and low-pass filtered with cutoff frequencies of 0.01 and 0.1 Hz, respectively, to remove slow signal drifts and physiological noise, such as cardiac and respiratory activity.

Then, the residual voxel time series were cleaned of motion artifacts using nuisance regression with confound regressors provided by fMRIPrep (McFee et al., 2015). Confound regressors accounted for head motion (3 translations + 3 rotations) and global signal fluctuations in white matter and cerebrospinal fluid.

Finally, since our primary interest was in neuronal responses to speech processing, the imaging data were temporally aligned with the stimulus segments. All subsequent preprocessing and analyses were performed on this aligned dataset, excluding periods in which participants provided answers to questions. We then restricted all functional images to gray matter by applying a group-level gray matter mask generated by averaging individual gray matter masks derived using fMRIPrep. In our analysis, we focus on the bilateral temporal lobes. Therefore, we extracted an approximate temporal lobe mask in MNI coordinate space using FSL (Smith et al., 2004). We defined the final temporal lobe mask by identifying voxels common to the approximate temporal lobe mask and the gray matter mask. Then, voxel-wise time series within the temporal lobes were normalized by segment-wise z-scoring and then linearly detrended, as implemented in PyMVPA (Hanke, 2009).

### 2.6. Behavioral performance analysis

To assess the behavioral efficacy of the speech degradation manipulation, we calculated participants’ average speech comprehension and listening effort ratings for clear and two degraded naturalistic stimuli. We evaluated the speech samples using a structured scale ranging from 1 (abysmally poor performance) to 4 (excellent performance) for speech comprehension. Additionally, we used a scale from 1 (low effort) to 4 (high effort) to assess listening effort. The speech comprehension and effort perception scores were analyzed separately, and each of them was entered into a repeated-measures analysis of variance (rm-ANOVA) with a 1-factor ‘’speech intelligibility’’ design that had three levels: clear (no degradation) and two types of speech degradation (mild and severe). We conducted all analyses using the Pandas library in Python. Values are reported as the mean (m) and the standard deviation (± SD). Also, we reported the partial eta squared (*ⴄ*^2^_p_) as a measure of the effect size of the performed rm-ANOVAs.

### 2.7. Feature Spaces: Mel-frequency spectrograms

Logarithmic Mel-frequency spectrogram (MFS) features are commonly used as sound representations to capture critical perceptual dynamics of human auditory perception (Stevens et al., 1937; Zwicker, 1961; Moore, 2012). MFS representations were used to identify components that capture spectrotemporal properties relevant to hearing-impaired listeners, reflecting the spectral resolution and frequency selectivity characteristic of impaired auditory processing (Bernstein et al., 2016; Kollmeier et al., 2016; Seo et al., 2022). It is employed to predict fMRI responses to naturalistic auditory stimuli (De Heer et al., 2017; Gong et al., 2023). MFS has been widely adopted in computational auditory neuroscience as a biologically and perceptually informed feature space for modeling cortical responses to complex, naturalistic auditory stimuli (De Heer et al., 2017; Santoro et al., 2017; Kell et al., 2018; Gong et al., 2023).

In the current study, we computed the MFS features from clear speech (speech without degradation) using the Python toolbox *Librosa* (McFee et al., 2015) specifically with *librosa.feature.melspectrogram* using the following parameters: sampling rate of 44100 Hz, window length of 850 ms (37485 samples), no overlap, 32 Mel-frequency bands spanning 100 Hz to 8 kHz, and a natural logarithmic transform applied to the power spectrogram to approximate perceptual loudness. This configuration yields one feature vector per 850 ms segment of auditory input, temporally aligned with the repetition time (TR) of the BOLD acquisition, as in previous encoding studies (De Heer et al., 2017; Gong et al., 2023).

### 2.8. Encoding Model Formulation, Estimation, and Evaluation

Voxel-wise encoding models (VWEMs) represent a powerful computational framework for understanding how the brain processes sensory information, particularly speech and language (Boos et al., 2021; Holdgraf et al., 2017; Leonard & Chang, 2014; Moerel et al., 2013). These models aim to predict brain activity in individual voxels based on features extracted from sensory stimuli, providing insights into how information is represented across different brain regions (Holdgraf et al., 2016; Naselaris et al., 2011; Okada et al., 2010).

In the current study, the VWEM describes the linear mapping between the spectrotemporal representation of speech, parameterized as a multi-frequency spectrogram (MFS), and the measured BOLD response in each voxel. Conceptually analogous to spectrotemporal receptive field (STRF) estimation in invasive electrophysiology (Holdgraf et al., 2016), the VWEM estimates how spectral acoustic features at different temporal delays drive population-level voxel activity in functional neuroimaging. An STRF is a linear time-frequency filter that characterizes the spectrotemporal patterns that best evoke neural population responses (Venezia et al., 2019). The resulting coefficient matrix defines the spectrotemporal tuning of voxel-wise population receptive fields, where the magnitude of each beta coefficient indexes the feature-specific encoding weight (or gain) across frequency bands and temporal lags.

Formally, the predicted BOLD response of voxel *v* at time *t*, denoted as R̂(*t*, *v*), is modeled as a weighted sum of the amplitudes of the Mel-frequency spectrogram (MFS) features across both frequency and time lags:

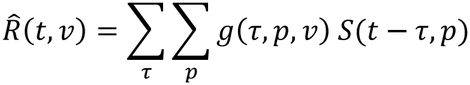

where *S*(*t* − *τ*, *p*) is the speech representation in the frequency band *p* and time lag *τ*, with *τ* ranging from 2 to 8 seconds (7 lags at TR intervals) to account for the hemodynamic response delay (Boos et al., 2021; Deniz et al., 2019; Huth, De Heer, et al., 2016) where *t* is the voxel’s acquisition time in seconds. The *g*(*τ*, *p*, *v*) represents the linear transformation matrix called set voxel-wise respective fields (Holdgraf et al., 2016), which specifies the contribution of each frequency band and temporal lag to the predicted BOLD signal of voxel *v*.

In this framework, the estimated coefficients *g*(*τ*, *p*, *v*) reflect the spectral and temporal sensitivity profile of the neuronal population sampled by each voxel (Dupré La Tour et al., 2025; Naselaris et al., 2015). Consequently, the VWEM provides an interpretable characterization of how cortical regions in the temporal lobe encode spectrotemporal features of speech.

Before model estimation, BOLD time series and MFS feature metrics were standardized (z-scored) separately within each movie segment and experimental condition. This normalization removed baseline offsets and variance differences across runs, placing predictors and BOLD response on a common scale. Consequently, the resulting VWEM beta coefficients, which represent estimated STRF gain across frequency bands and temporal delays, reflect standardized encoding weights that index each acoustic feature’s relative contribution to the predicted BOLD response rather than raw signal magnitude. Critically, we used normalized MFS features derived exclusively from the clear speech (no degradation) condition to predict BOLD responses across all listing conditions (CS, MD, and SD). Holding the predictor feature space constant ensured that condition-dependent shifts in estimated STRFs isolated AC tuning changes resulting from physical variations in the acoustic input.

Finally, VWEMs were estimated separately for each participant and condition using multivariate ridge regression (Hoerl & Kennard, 1970). Each voxel’s model predicted its BOLD response based on the corresponding MFS features, resulting in one model per voxel within the temporal lobes for each participant and listening condition (CS, MD, SD; Figure 3).

**Figure 3:**
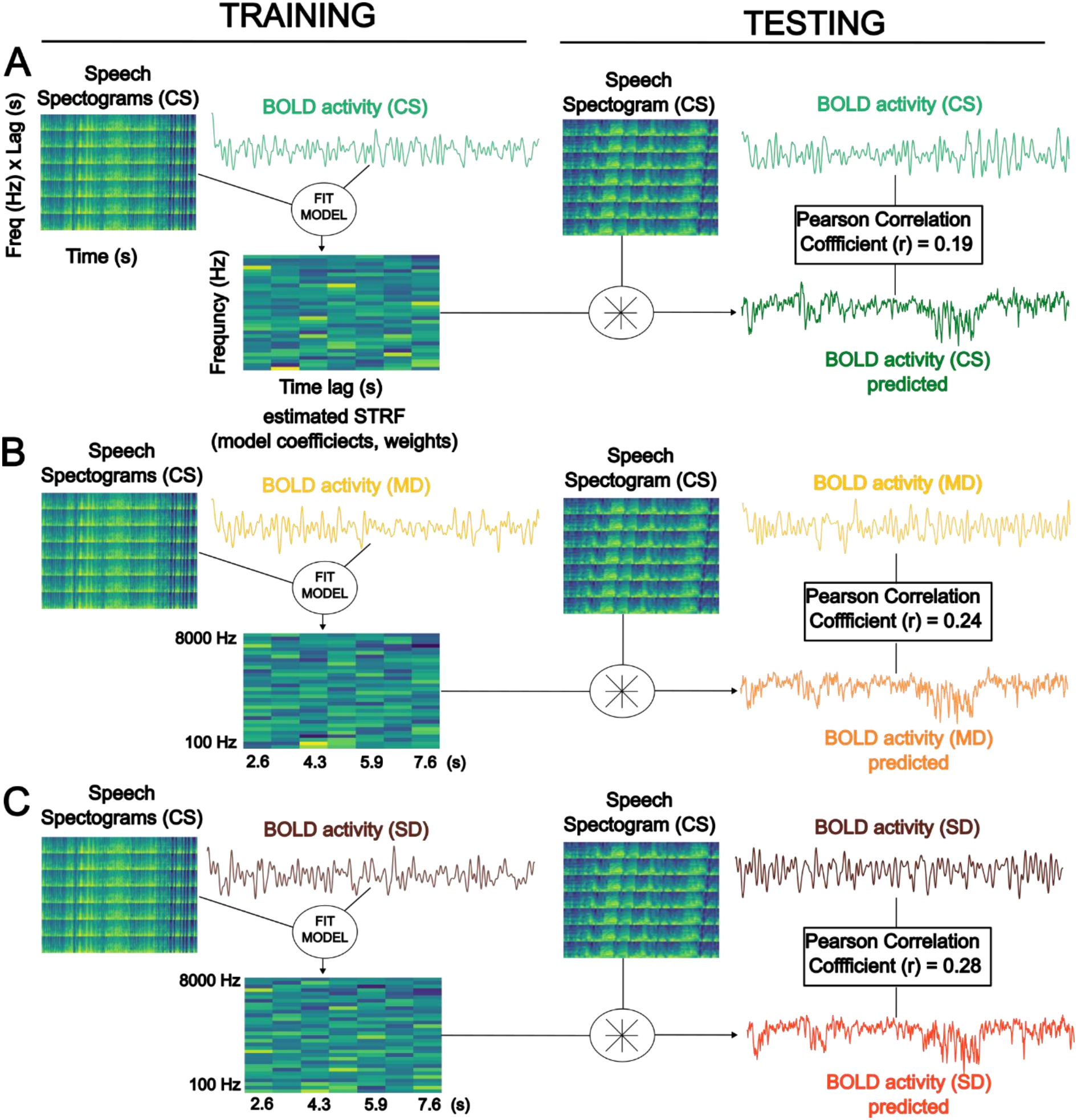
Voxel-wise spectrotemporal receptive file (VWSTRF) encoding model framework across listening conditions. Continuous clear speech (CS) was transformed into a 32-channel logarithmic Mel-frequency spectrogram (MFS; 100-8000 Hz, 850 ms TR matching). Predictor matrices across 7 temporal delays (2.55-7.65 s) were fit to BOLD time series using regularized ridge regression within a nested leave-one-segment-out cross-validation framework. Holding predictor feature spaces constant across conditions (CS, MD, SD) isolated active cortical retuning (Δβ) from physical changes. (A-C) Observed versus model-predicted BOLD time series and estimated VWSTRF weights for a representative functional voxel in Heschl’s gyrus during clear speech (A), mild degradation (B), and severe degradation (C).

We evaluated encoding models using nested cross-validation and a leave-one-segment-out approach (Kriegeskorte et al., 2009; Varoquaux et al., 2017). For each participant, we left out one movie segment for testing and trained the voxel-wise regularized linear regression on the remaining five segments. This process was repeated six times, each time omitting a different segment. The penalty term lambda of the regression model was optimized using five-fold cross-validation within the training set. Prediction accuracy was measured by calculating the Pearson correlation coefficient (*r*) between the predicted and observed voxel time series for each left-out segment. Next, for each voxel, participant, and listening condition, we Fisher z-transformed the *r* values across the six left-out segments, averaged them, and back-transformed them to obtain a summary metric of cross-validated prediction performance. We calculated the corresponding p-values for descriptive completeness only and did not interpret this as a formal statistical test. Voxels with high, positive correlation values and p-values below 0.05 were considered reliably predicted by the model, indicating that their activity patterns were well explained by the acoustic features.

### 2.9. Auditory cortex parcellation

Anatomical regions of interest (ROIs) were defined using the Harvard–Oxford cortical atlas implemented in FSL. We focused on four bilateral regions in the superior temporal cortex that underlie hierarchical stages of auditory and speech processing: Heschl’s gyrus (HG), planum temporale (PT), and anterior and posterior superior temporal gyrus (STGa and STGp). HG has been implicated in early auditory cortical analysis of basic acoustic features. PT has been associated with the analysis and integration of complex spectrotemporal sound features (Griffiths & Warren, 2002). Posterior STG has been linked to sublexical and phonemic aspects of speech processing (Chang et al., 2010), whereas anterior STG has been implicated in syntactic linguistic processing for speech comprehension (Hickok & Poeppel, 2007; Scott, 2000).

Functional voxel selection for each participant within each anatomical ROI was determined based on encoding model performance (*r*) during the baseline clear speech (CS) condition. Voxels exhibiting high positive cross-validated prediction accuracy (*r>0,* p<0.05) were retained for downstream analyses. This procedure defined spatially constrained functional ROIs characterized by reliable spectrotemporal encoding under optimal listening conditions.

The functional voxel masks identified with clear speech were subsequently applied to extract model coefficients and performance metrics across the degraded listening conditions (mild and severe simulated hearing loss). Holding voxel identity constant across experimental conditions ensured that observed cross-condition shifts reflected functional neural re-tuning rather than spatial sampling artifacts (Kriegeskorte et al., 2009).

### 2.10. Encoding Model Coefficients and Statistical Testing

For every retained voxel, regression coefficients were extracted from all six training iterations of the cross-validation procedure and averaged to yield a stable spectrotemporal weight estimate. All coefficients were then z-scored by subtracting the mean and dividing by the standard deviation to normalize their distributions across voxels and participants. This step eliminated differences in baseline amplitude, enabling direct comparisons of relative tuning patterns across experimental conditions (Holdgraf et al., 2016).

To characterize each voxel’s overall spectral tuning profile, we averaged regularized encoding coefficients (STRF weights) across temporal lags, producing a single 32-dimensional frequency vector per voxel, participant, and listening condition. To align feature extraction with the acoustic characteristics of the degradation manipulation, the Mel-frequency spectrum (100-8000 Hz) was divided into three zones corresponding to the operational regimes of the simulated audiometric profiles (Figure 1): a low-frequency zone (100-1000 Hz; 11 channels; capturing the low-attenuation audibility plateau; hereafter referred to as the low-frequency sub-band envelope), a mid-frequency zone (1000-4000 Hz; 13 channels; spanning the steep audiometric transition slope), and a high-frequency zone (4000-8000 Hz; 8 channels; representing the severe attenuation floor). We calculated mean beta coefficients within each zone, yielding three summary metrics per condition for two-way repeated-measures ANOVAs.

To evaluate gain modulation across conditions, defined here as changes in the magnitude of feature-specific encoding weights, we computed differential contrast vectors relative to the baseline clear speech condition. Specifically, we calculated contrasts of mild degradation minus clear speech (MD-CS) and severe degradation minus clear speech (SD-CS) for each frequency zone, voxel, and participant. These contrast metrics indexed localized shifts in the cortical encoding gain, reflecting condition-dependent re-weighting of acoustic feature contributions to predicted BOLD responses (Holdgraf et al., 2016).

At the group level, statistical inference on spectrotemporal re-tuning was performed using two-way repeated-measures ANOVAs separately within each anatomical ROI. The rm-ANOVA design included two within-subject factors: frequency zone (three levels: low [100-1000 Hz], mid [1000-4000 Hz], and high [4000-8000 Hz]) and listening condition contrast (two levels: MD-CS and SD-CS). The dependent variable was average encoding gain contrast (Δβ), quantifying feature-weight modulation relative to the baseline clear speech condition. This analysis evaluated whether cortical tuning shifts under simulated hearing loss were frequency-specific and whether gain re-weighting scaled with degradation severity. Values are reported as mean (M) and standard deviation (±SD). We also included partial eta squared (*ⴄ*^2^_p_) as a measure of effect size for the ANOVAs conducted, when a significant main effect or interaction was found, post-hoc comparisons were made using paired-sample t-tests. All post-hoc p-values were adjusted for multiple comparisons using the false discovery rate (FDR) procedure, as outlined by Benjamini and Hochberg (1995). To assess directional effects, we examined both the sign and magnitude of the mean gain difference, indicating whether each frequency zone showed increased or decreased model gain compared with the clear-speech baseline. This hierarchical approach, from voxel-wise encoding coefficients to ROI-level repeated-measures statistics, provided a detailed understanding of how frequency-specific neural gain adapts in response to progressive acoustic degradation. FDR correction was applied separately within each ROI across all pairwise comparisons (*q*<0.05).

### 2.11 Multivariate Pattern Classification of ROI-Averaged STRF Profiles

To evaluate whether acoustic degradation induces population-level spectrotemporal receptive field (STRF) reorganization that generalizes across individual listeners, we performed multivariate classification using a leave-one-subject-out (LOSO) cross-validation framework with linear support vector machines (SVMs; Pereira et al., 2009; Varoquaux, 2018).

For each participant, region of interest (HG, PT, STGa, STGp) and listening conditions (CS, MD, SD), STRFs comprising 32 Mel-frequency bands across 7-time lags (32x7=224 features) were aggregated into ROI-level representations by averaging across all retained voxels and runs (as described in Section 2.9). Thus, the linear SVM classifier operated directly on participant-level, ROI-averaged spectrotemporal tuning profiles, evaluating condition separability based on population gain reorganization across human Brains.

We evaluated classification performance across two pairwise conditions: CS vs. MD and CS vs. SD. Decoders were trained using either the full spectrum (32 channels) or discrete frequency-zone sub-bands (Figure 1): low (100-1000 Hz; 11 channels), middle (1000-4000 Hz; 13 channels), and high (4000-8000 Hz; 8 channels). Hyperparameter tuning was conducted within a nested cross-validation scheme evaluating candidate penalty parameters (C in {0.01, 0.1, 1, 10}) and identified C=0.01 as the optimal choice across outer folds. In each outer LOSO fold, flattened feature vectors were z-scored using training-set statistics only before model fitting to prevent information leakage.

Primary performance metrics included mean cross-validated LOSO accuracy, macro *F*_1_-score, and area under the receiver operating characteristic curve (ROC-AUC). Statistical significance was assessed using non-parametric permutation testing (N=10000 iterations) with label randomization performance via within-subject pairwise condition flipping to preserve subject-level dependency structures. Multiple comparisons across all ROI x contrast x frequency-model tests were controlled using Benjamini-Hochberg False Discovery Rate (FDR, *q*<0.05).

## 3. Results

### 3.1 Summary of Results and Hypothesis Testing

**1- Behavioral Dissociation:** Language comprehension declined progressively with degradation (CS > MD > SD), whereas subjective listening effort increased sharply (SD > MD > CS), establishing dissociable perceptual and cognitive demands under simulated hearing loss (SHL).

**2- Enhanced Prediction Accuracy in Core Auditory Regions:** Prediction accuracy in HG and PT increased during severe degradation, confirming that cortical tracking is enhanced rather than attenuated under acoustic degradation.

**3- Low-Frequency Gain Adaptation:** Low-frequency encoding weights (Δβ; 100-1000 Hz) increased under degradation across all temporal ROIs, demonstrating active prioritization of acoustically preserved low-frequency envelope cues. Conversely, high-frequency weights (4000–8000 Hz) decreased, reflecting the passive reduction of acoustic energy in this upper band.

**4- Hierarchical Reorganization:** Frequency zone x listening condition contrast interactions were absent in core auditory regions (HG, PT) but highly significant in higher-order temporal cortex (aSTG, pSTG), uncovering a functional transition from invariant core gain control to flexible higher-order cortical re-tuning.

### Formal Hypothesis Testing

Our three hypotheses were tested as follows:

### H1: Enhanced Gain on Low-Frequency Features under Degradation

Estimated VWSTRF coefficients showed significantly higher low-frequency weights than high-frequency weights under both mild and severe degradation (HG: t_(29)_=7.45, p=3×10⁻⁸ for SD-CS; PT: t_(29)_=7.3, p=1×10⁻⁷ for SD-CS). This pattern held even when intelligibility was substantially reduced, consistent with preserved encoding of temporal envelope cues.

### H2: Dissociation between Cortical Encoding and Behavioral Comprehension

BOLD prediction accuracy in HG increased 23% from clear speech (r=0.13±0.02) to severe degradation (r=0.16±0.03; t_(29)_=3.66, p=0.001), while behavioral speech comprehension declined 65% (CS: 3.8±0.2 vs. SD: 1.3±0.3; t_(29)_=49, p=5×10⁻²⁹). This inverse relationship demonstrates that enhanced cortical envelope tracking does not index successful speech comprehension.

### H3: Hierarchical Divergence in Frequency-specific Tuning

Frequency zone × listening condition contrast interactions were absent in core auditory regions (HG: F_(2,58)_=2.2, p=0.1; PT: F_(2,58)_=0.72, p=0.4) but significant in higher-order temporal cortex (STGa: F_(2,58)_=5.5, p=0.007; STGp: F_(2,58)_=8.7, p=0.001), demonstrating invariant automatic gain control in core auditory regions versus flexible, stream-specific tuning in higher-order temporal cortex areas.

### 3.2 Behavioral Dissociation Between Speech Comprehension and Subjective Listening Effort

Figure 5 illustrates the average behavioral ratings of speech comprehension and listening effort recorded during naturalistic movie listening to the audio-only version of the film “Forrest Gump”, under baseline clear speech (CS), mild degradation (MD, S2 profile), and severe degradation (SD, N4 profile).

A one-way repeated-measures ANOVA revealed a robust, highly significant main effect of listening condition on both speech comprehension (F_(2,58)=_556, p=1×10⁻^30^, *ⴄ*^2^_p_=0.90) and subjective listening effort ratings (F_(2,38)_=131, p=8×10⁻^18^, *ⴄ*^2^_p_=0.82). Post-hoc pairwise comparisons with Bonferroni correction confirmed that speech comprehension declined systematically as acoustic degradation increased: comprehension scores in the CS condition (mean=3.8, SD=±0.2) were significantly higher than in the MD condition (2.6±0.3; t_(29)=_14.5, p=2×10⁻^14^) and the SD condition (1.3±0.3; t_(29)_=49, p=5×10⁻^29^). Comprehension scores in MD were likewise significantly higher than in SD (t_(29)_=15, p=8×10⁻^15^).

Conversely, post-hoc pairwise comparisons (Bonferroni correction) showed that subjective listening effort increased monotonically with degradation severity. Effort ratings under SD condition (mean=3.5, SD=±0.6) were significantly higher than under MD condition (2.3±0.5; t_(19)_=6.9, p=4×10⁻^6^) and the CS condition (1.1±0.1; t_(19)_=15.6, p=7×10⁻^12^). Listening effort in the MD was also significantly higher than in CS (t_(19)_=10.2, p=1×10⁻^10^). Together, these behavioral results demonstrate a clear functional divergence: while perceptual speech comprehension degrades monotonically under simulated hearing loss, cognitive listening effort is progressively recruited to maintain auditory processing under challenging conditions.

### 3.3 Voxel-wise prediction accuracy across novel speech under simulated hearing loss

Voxel-wise encoding models (VWEMs) trained on MFS features of clear speech reliably predicted BOLD time series across novel speech segments in both clear and degraded listening conditions (Figure 4). We trained the VWEMs on clear speech MFS features across all three listening conditions to evaluate the effects of acoustic input degradation on the frequency band-specific gain represented by the encoding model coefficients in voxels with sufficiently good encoding performance.

**Figure 4:**
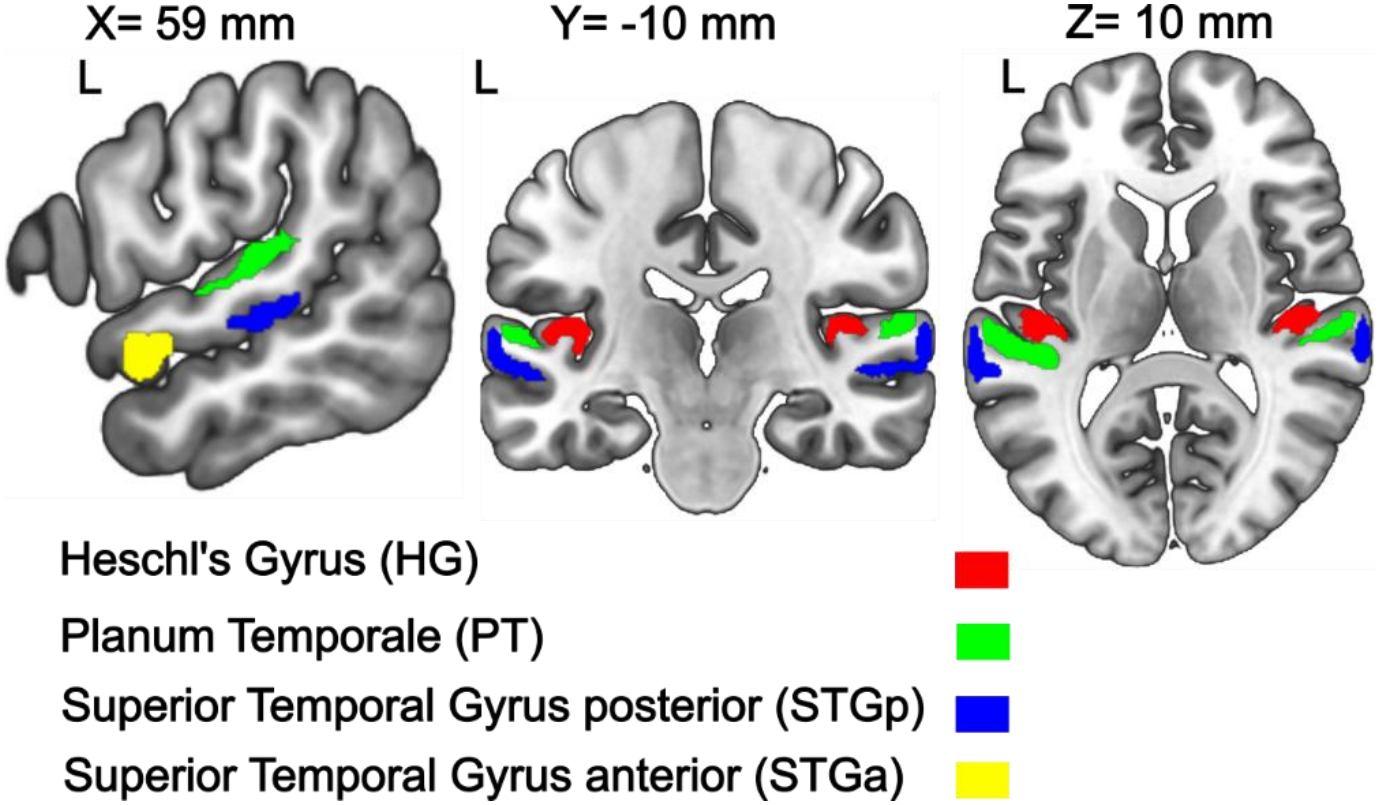
Superior temporal cortical regions of interest (ROIs). Anatomical ROIs defined from the Harvard–Oxford cortical atlas in FSL and projected onto bilateral temporal lobes of the MNI152 template using MRIcroGL software.

**Figure 5:**
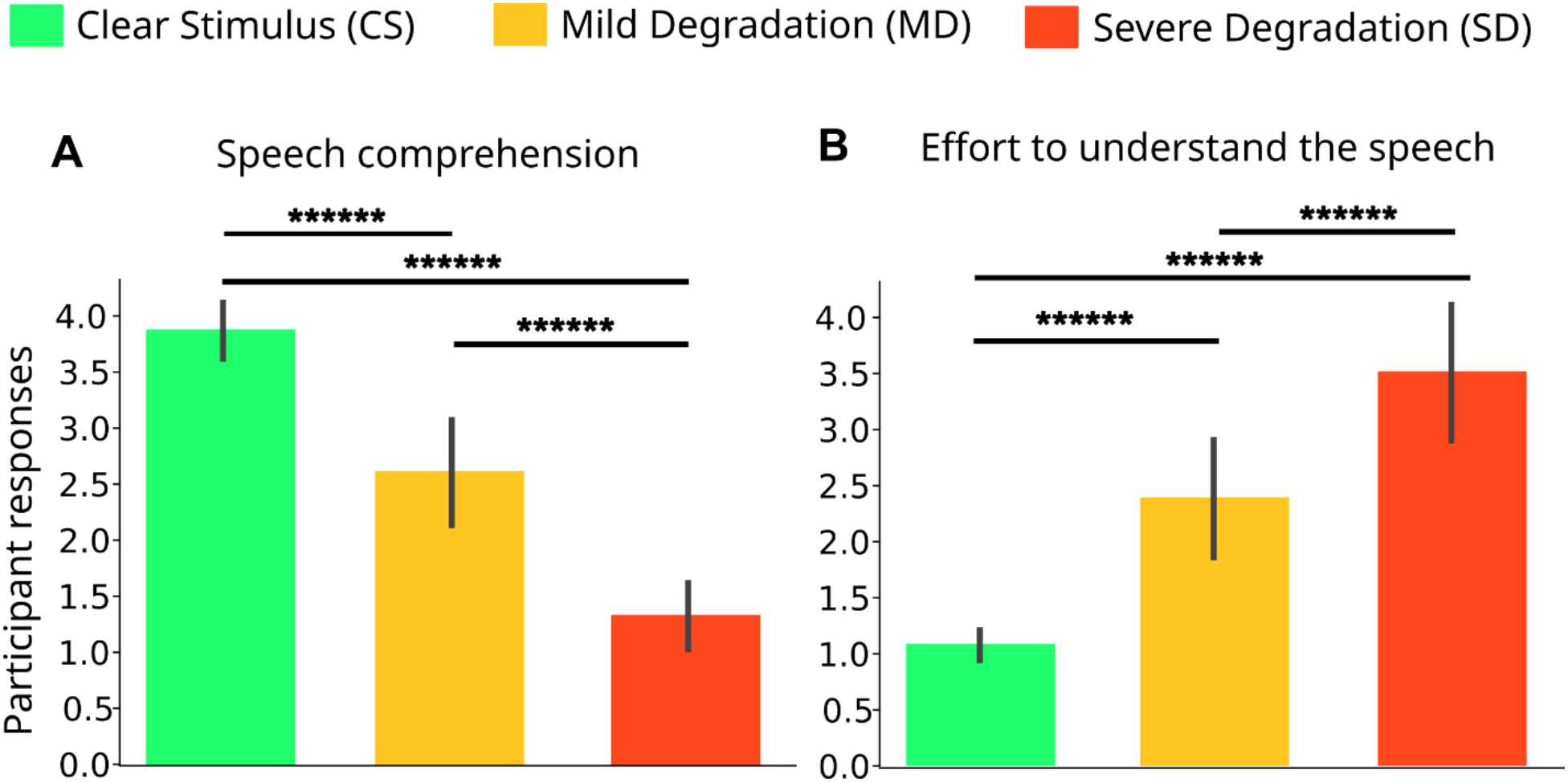
Behavioral dissociation between speech comprehension and subjective listening effort. (A) Speech comprehension ratings across the experimental listening conditions (1=poor, 4=excellent), showing a steep, monotonic decline from baseline clear speech (CS) to mild degradation (MD) and severe degradation (SD). (B) Subjective listening effort rating (1=low, 4=high), demonstrating a monotonic increase as acoustic degradation escalates. Bars represent the group means across participants, and error bars denote the standard deviation across participants. Statistical significance for post-hoc pairwise comparisons (Bonferroni-corrected): ******p<0.000001.

Statistically significant cross-validated prediction accuracies were primarily observed across bilateral superior temporal cortices, including Heschl’s gyrus (HG), planum temporale (PT), and both anterior and posterior divisions of the superior temporal gyrus (STGa, STGp).

Predictive performance was most highest in core auditory regions, with individual voxel correlation reaching a peak value of (*r*= 0.46) in the HG under severe degradation (Figure 6A). Notably, the lower correlation values observed for ROI-averaged prediction accuracy metrics (Figure 6B) relative to individual peak voxel maps reflect three complementary factors: spatial averaging across functional subdomains, variable spatial extent of retained function mask across anatomical ROIs, and inter-individual variation in fine-scale cortical organization. To ensure statistical independence and prevent larger ROIs from biasing group-level inference, we averaged voxel-wise prediction accuracy metrics (*r*>0, p<0.05) within each participant’s functional ROIs before entering repeated-measures ANOVAs.

**Figure 6:**
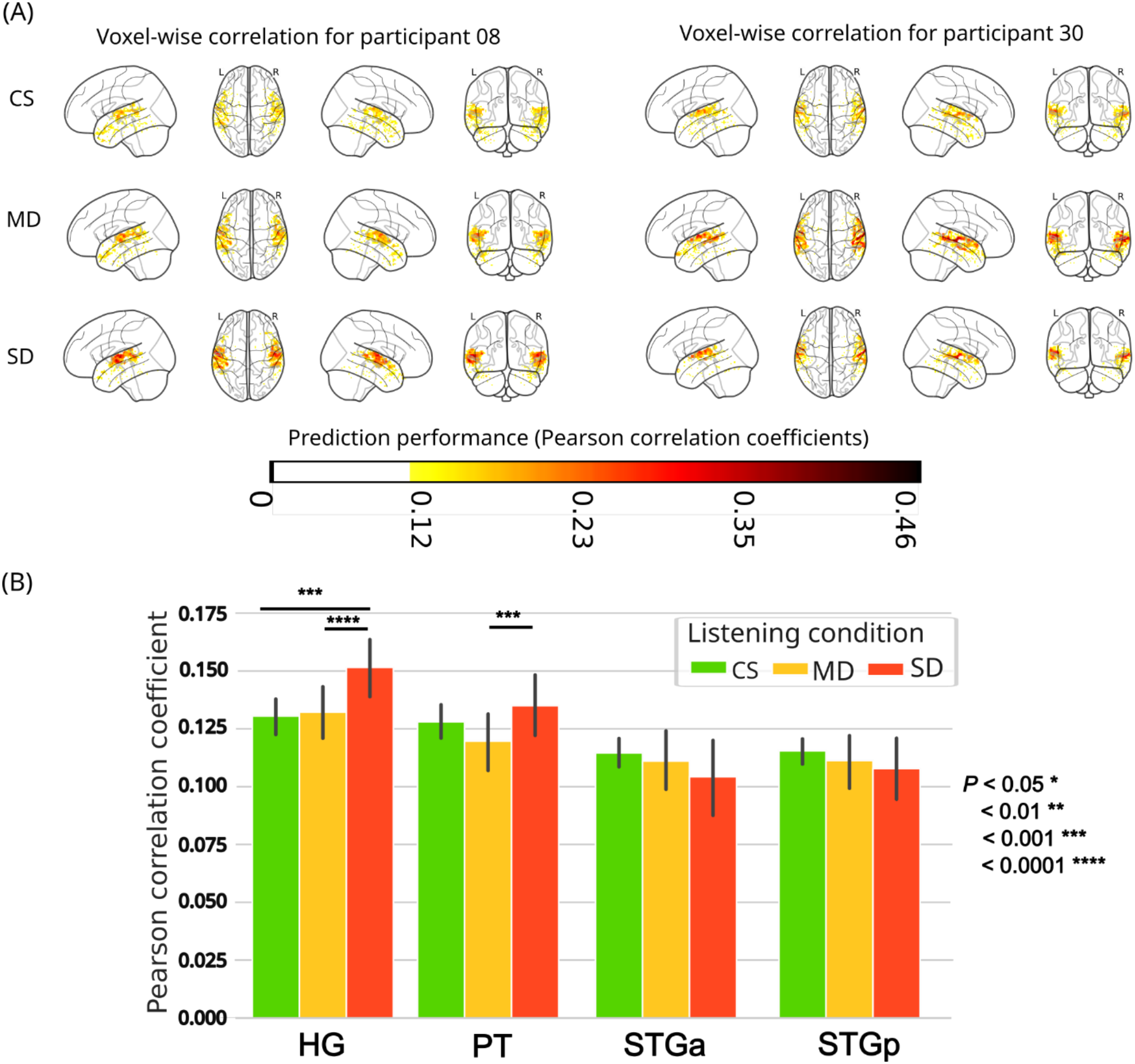
Voxel-wise encoding model prediction accuracy across novel speech under simulated hearing loss. Pearson correlation coefficients between predicted and observed BOLD responses are shown for each voxel within the temporal lobe across the three listening conditions: clear speech (CS), mild degradation (MD), and severe degradation (SD). (A) Data are presented for two exemplary participants, illustrating the spatial distribution of encoding model performance across auditory cortical regions. (B) Mean Pearson correlation is shown for each region of interest (ROI) and listening condition. Error bars represent ±SD across participants.

To quantify how encoding prediction accuracy metrics varied across levels of simulated hearing loss (SHL; CS, MD, and SD), we conducted one-way repeated-measures ANOVAs separately within each anatomical ROI (HG, PT, STga, STGp) using Fisher z-transformed correlation coefficients. We observed significant main effects of listening condition in core auditory regions (HG and PT; Figure 6B), where higher-order temporal cortex regions (STGa and STGp) showed no significant modulation of overall prediction accuracy across conditions.

In HG, the main effect of listening condition was highly significant (F_(2,58)_=14.1, p=1×10⁻⁵, *ⴄ*^2^_p_=0.1). Post-hoc pairwise comparisons (FDR-corrected) revealed no significant difference in encoding prediction accuracy between MD (mean=0.135, SD=±0.03) and CS (mean=0.130, SD=±0.02, t_(29)_=0.5, p=0.6). However, SD (mean=0.16, SD =±0.03) yielded significantly higher prediction accuracy than both CS (*t*_(29)_=3.66, p=0.001) and MD (*t*_(29)_=5.41, p=2×10⁻⁵). This selective boost in HG prediction accuracy under severe SHL indicates that the core auditory cortex region maintains robust tracking of degraded speech signals despite the loss of fine high-frequency acoustic details, pointing toward a dynamic re-weighting of underlying feature sensitivity.

In PT, the main effect of listening condition was also significant (F_(2,58)_=5.41, p=0.007, *ⴄ*^2^_p_ =0.03). Post-hoc pairwise comparisons (FDR-corrected) demonstrated that this main effect was driven by a significant increase in prediction accuracy for SD (mean=0.13, SD=±0.03) compared with MD (mean=0.11, SD=±0.03, t_(29)_=4.6, p=0.0002). Neither MD nor SD differed significantly from baseline CS (mean=0.128, SD=±0.02, both p>0.12 after FDR correction).

This non-monotonic pattern indicates that encoding modulation in PT is primarily driven by the step transition between mild and severe acoustic degradation, and that inter-subject functional variability prevents individual-condition contrasts relative to baseline from reaching statistical significance.

In contrast, STGa and STGp showed no evidence of a significant effects of SHL on prediction accuracy: STGa (F_(2,58)_=1.29,p= 0.3); STGp (F_(2,58)_=1.26, p=0.3), and paired post-hoc contrasts were non-significant after correction (all p>0.3). Although the mean prediction accuracies showed a subtle inverse trend across conditions in these ROIs, this was accompanied by substantial inter-individual variability, particularly in STGa (SD=0.018-0.05) compared with STGp (SD=0.016-0.03). Thus, overall linear prediction accuracy remained stable across SHL conditions within higher-order temporal cortex regions.

### 3.4 Frequency-specific Spectrotemporal receptive field adaptation to simulated hearing loss

To determine how spectrotemporal feature weighting reconfigures under acoustic degradation, we evaluated model coefficients (VWSTRF gain weights) across listening conditions relative to baseline clear speech. Specifically, we tested whether functional adaptation under simulated hearing loss (SHL) corresponds to a targeted gain shift within specific acoustic frequency bands across the temporal cortical hierarchy.

We conducted two-way repeated-measures ANOVAs separately within each anatomical ROI, testing the within-subjects factors of frequency zone (three levels: low [100-1000 Hz], mid [1000-4000 Hz], high [4000-8000 Hz]) and listening condition contrast (two levels: MD-CS and SD-CS). A robust, highly significant main effect of frequency zone was observed across all temporal ROIs, revealing systematic differences in low-, mid-, and high-frequency gain modulation under degraded listening conditions (HG: F_(2,58)_=33.7, p=1×10⁻^9^, *ⴄ*^2^_p_=0.4; PT: F_(2,58)_= 36.1, p=7×10⁻^9^, *ⴄ*^2^_p_=0.45; STGa: F_(2,58)_=17.9, p=9×10⁻^7^, *ⴄ*^2^_p_=0.3; STGp: F_(2,58)_=47.1, p =2×10⁻^11^, *ⴄ*^2^_p_=0.5). Across the temporal hierarchy, the predominant re-tuning profile was characterized by a reliable gain enhancement in the low-frequency zone (100-1000 Hz) accompanied by a relative decrease in the high-frequency zone (4000-8000 Hz) relative to clear speech (Figure 7B).

**Figure 7.**
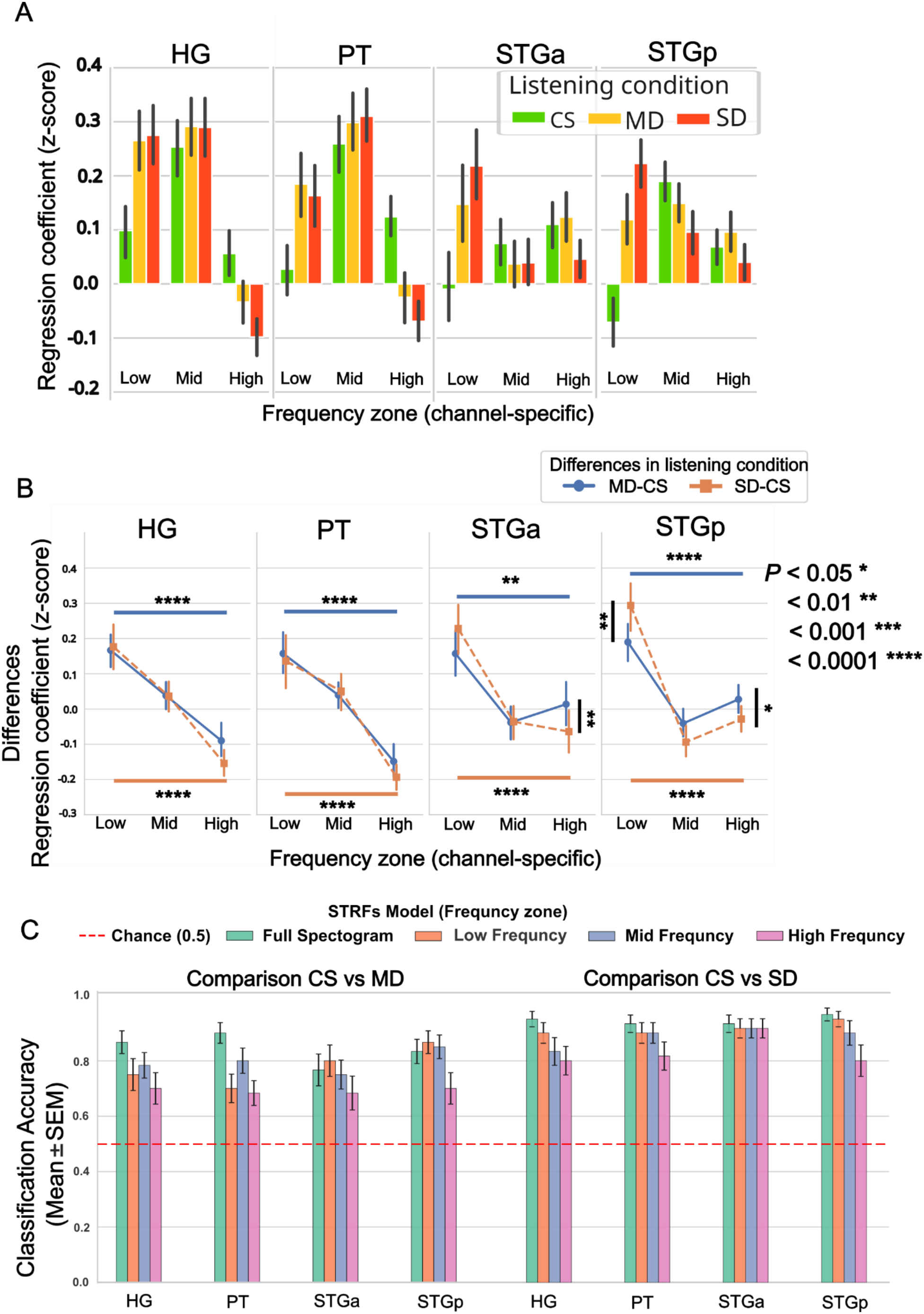
Spectrotemporal receptive field (STRF) weight adaptation and multivariate SVM pattern classification. (A) Mean baseline STRF gain weights (β) across Low (100-1000 Hz), Mid (1000-4000 Hz), and (4000-8000 Hz) frequency zones for clear and degraded speech. (B) Differential gain contrast profiles (Δβ=MD-CS and SD-CS), illustrating active low-frequency gain amplification (Δβ>0) alongside high-frequency decrease across temporal ROIs. (C) Leave-one-subject-out (LOSO) multivariate linear SVM decoding performance (accuracy %) across ROIs for full-spectrum and sub-band feature models, demonstrating high cross-subject separability (90%-96.7%) driven mostly by low-frequency envelope channels. Error bars denote standard deviation.

Post-hoc pairwise comparisons (FDR-corrected) demonstrated that in HG, both severe (SD) and mild (MD) degradations produced significantly higher low-frequency than high-frequency encoding weights. For the SD-CS contrast, low-frequency gain weights (mean=0.18, SD=±0.02) significantly higher than high-frequency weights (mean=−0.15, SD=±0.02; t_(29)_=7.45, p=3×10⁻8). Similarly, for MD-CS contrast, low-frequency gain weights (mean=0.16, SD=±0.13) were significantly exceeded high-frequency weights (mean=−0.09, SD=±0.13; t_(29)_=7.3, p=5×10⁻8). An identical pattern emerged in PT: low-frequency weights were significantly higher than high-frequency weights for both SD-CS contrast (mean=0.14, SD=±0.2) vs. (mean=-0.19, SD=±0.1; t_(29)_=7.3, p=1×10⁻7) and MD-CS contrast (mean=0.16, SD=±0.17) vs. (mean=−0.15, SD=±0.13; t_(29)_=7.6, p=1×10⁻7).

Critically, frequency zone x listening condition contrast interactions were absent in the core auditory areas (HG: F_(2,58)_=2.2, p=0.12; PT: F_(2,58)_=0.72, p=0.4), but were highly significant in higher-order temporal cortex (STGa: F_(2,58)_=5.5, p=0.007, *ⴄ*^2^_p_=0.03; STGp: F_(2,58)_=8.7, p=0.001, *ⴄ*^2^_p_=0.07). This hierarchical pattern divergence demonstrates that core auditory regions implement a stable, invariant low-frequency gain adjustment regardless of degradation severity, whereas higher-order temporal areas exhibit flexible, listening condition-dependent reshaping of spectral sensitivity.

Follow-up post-hoc pairwise comparisons (FDR-corrected) revealed distinct functional drivers for these interactions in higher-order temporal areas. In STGa, the interaction was primarily driven by a significant reduction in high-frequency feature gain under severe degradation relative to mild degradation (MD-CS > SD-CS; t_(29)_=3.25, p=0.008). A trend toward low-frequency gain enhancement under severe degradation did not reach significance after FDR correction (MD-CS < SD-CS; t_(29)_=2.04, p=0.07), while mid-frequency gain weights remained unchanged. In contrast, the interaction in STGp was mainly driven by a robust low-frequency gain enhancement under severe degradation (MD-CS < SD-CS; t_(29)_=3.12, p=0.01, Cohen’s d=0.61). Mid- and high-frequency gains in pSTG exhibited smaller, inverse shifts (MD-CS > SD-CS; mid: t_(29)_=2.2, p=0.04, Cohen’s d=0.45; high: t_(29)_=2.5, p=0.03, Cohen’s d=0.52). Together, these findings indicate that under severe SHL, STGp selectively amplifies low-frequency acoustic envelope tracking, prioritizing robust low-frequency temporal cues when high-frequency spectral details are missing.

### 3.5 Multivariate Pattern Decoding Reveals High Cross-Subject Pattern Separability of Population STRF Profiles

To determine whether acoustic degradation induces population-level spectrotemporal receptive field (STRF) reorganizations that generalize across individual listeners, we evaluated linear SVM decoders within a leave-one-subject-out (LOSO) cross-validation framework (Figure 7C).

Across all regions of interest (HG, PT, STGa, STGp), experimental contrasts, and frequency-sub-band models, Classification performance significantly exceeded empirical chance (∼50%; all p<0.0002). Macro *F*_1_-scores closely mirrored overall decoding accuracies, confirming balanced sensitivity and specificity without majority-class classification bias (Sokolova & Lapalme, 2009). Under severe degradation (CS vs SD), full-spectrum STRF profiles yielded near-ceiling decoding accuracy across the temporal hierarchy, peaking at 96.7±2.3% in STGp (*F*_1_=0.967, ROC-AUC=0.97, p<0.0002), 95±2.8% in HG (*F*_1_=0.95, ROC-AUC=0.99, p<0.0002), and 93.3±3.2% in PT (*F*_1_=0.93, ROC-AUC=0.98, p<0.0002). Frequency-sub-band classification confirmed that decoding between listening conditions relied primarily on low-frequency STRF feature weights (100-1000 Hz), achieving 95±2.8% accuracy in STGp (*F*_1_=0.95, ROC-AUC=0.96, p<0.0002) and 90±3.7% in both HG (*F*_1_=0.9, ROC-AUC=0.98, p<0.0002) and PT (*F*_1_=0.9, ROC-AUC=0.94, p<0.0002).

Under mild degradation (CS vs. MD), full-spectrum decoding accuracy remained high in core auditory regions (HG: 86.7±4.1%, *F*_1_=0.867, ROC-AUC=0.92, p<0.0002; PT: 90%±3.7%, *F*_1_=0.9, ROC-AUC=0.93, p<0.0002). However, frequency-sub-band feature contributions diverged hierarchically: whereas core regions relied predominantly on mid-frequency channels (1000-4000 Hz; HG: 78.3%, *F*_1_=0.783, ROC-AUC=0.99, p<0.0002; PT: 80%, *F*_1_=0.8, ROC-AUC=0.99, p<0.0002), STGp exhibited superior decoding performance when restricted to low-frequency envelope channels (86.7%±4.1%, *F*_1_=0.867, ROC-AUC=0.89, p<0.0002), notably outperforming its own full-spectrogram model (83.3%, *F*_1_=0.833, ROC-AUC=0.99, p<0.0002).

Together, these multivariate pattern decoding results confirm that spectrotemporal STRF weight shifts under simulated hearing loss are highly consistent across individual brains, demonstrating robust, population-level feature re-tuning that prioritizes low-frequency acoustic envelope tracking even under severe intelligibility loss.

## 5. Discussion

Understanding speech under naturalistic listening conditions critically depends on the capacity of the human auditory cortex (AC) to dynamically encode spectrotemporal features. Both may become harder as acoustic signals degrade (De Heer et al., 2017; Holdgraf et al., 2016). By combining voxel-wise encoding models (VWEMs) with continuous naturalistic speech presented under simulated hearing loss (SHL), we mapped population-level spectrotemporal receptive field (STRF) reorganization across the temporal auditory hierarchy. Our findings challenge the prevailing assumption that acoustic degradation uniformly attenuates cortical responses. Instead, we uncovered a systematic, frequency-specific reorganization: low-frequency spectrotemporal gain (< 1000 Hz) was selectively enhanced in core auditory regions, while higher-order temporal cortex exhibited flexible, severity-dependent spectral re-tuning. Critically, although behavioral comprehension declined sharply and subjective listening effort increased, cortical tracking of low-frequency temporal envelope features persisted and, in core auditory areas, even increased.

Our findings provide direct empirical support for all three hypotheses:

• **Low-Frequency Envelope Prioritization (H1):** Cortical encoding during degraded listening shifted reliance toward low-frequency spectrotemporal features (<1000 Hz), preserving robust acoustic tracking and highly generalizable STRF weight profiles (≥90% decoding accuracy) despite severe intelligibility loss.

• **Neural-Behavioral Dissociation (H2)**: Voxel-wise encoding fit and behavioral comprehension exhibited a striking dissociation: encoding model accuracy (*r*) in HG increased by +23% under severe degradation despite a 65% collapse in speech comprehension. This inverse relationship demonstrates that enhanced AC envelope tracking reflects compensatory gain modulation rather than successful sentence-level parsing.

• **Hierarchical Functional Division (H3)**: Frequency-specific encoding shifts diverged across AC hierarchically: core auditory regions (HG, PT) implement an invariant, low-frequency automatic gain control mechanism, whereas higher-order temporal regions (STGa, STGp) exhibited flexible, frequency zone spectral re-tuning. This nonprimary adaptability was corroborated by LOSO SVM decoding in STGp, where restricting features to low-frequency channels yielded superior accuracy (86.7%) over its full-spectrum model (83.3%).

### Enhanced Low-Frequency Encoding Under Simulated Hearing Loss

In the simulated SHL profiles, high-frequency acoustic energy is heavily attenuated, whereas low-frequency temporal envelope cues remain relatively preserved, providing a critical acoustic scaffold for speech perception (Shannon et al., 1995). Across auditory regions, we observed robust low-frequency dominance in VWSTRF coefficients (Figure 7A, B). Time-varying envelopes within low-frequency acoustic channels (100-1000 Hz) carry slow amplitude modulation (<8 Hz) corresponding to syllabic and prosodic speech structure, cues that remain acoustically informative even when higher spectral details are missing (Rosen, 1992). Core auditory regions HG and PT exhibited stable low-frequency preferences across all conditions, consistent with their roles in spectrotemporal feature extraction and modulation filtering (Griffiths & Warren, 2002; Hamilton et al., 2021; Santoro et al., 2014). Crucially, all core auditory areas investigated here amplified low-frequency gain (Δβ>0) under severe SHL. LOSO SVM decoding corroborated this shift, with low-frequency feature weights alone yielded near-ceiling cross-subject separability in both HG and PT (90±3.7%).

Together, these findings show that early auditory cortex activity reorganizes into a robust population code prioritizing low-frequency temporal envelope cues under severe sensory loss.

### Dissociating Voxel-Wise Encoding Accuracy from Behavioral Comprehension

Regional prediction accuracy (*r*) revealed distinct functional patterns across the temporal auditory hierarchy. In HG, encoding model prediction accuracy was significantly higher during severely degraded listening compared to clear speech (*r*=0.16 vs. *r*=0.13). Similarly, PT showed higher prediction accuracy under severe degradation than under mild degradation. These increases indicate that severely degraded speech elicits stronger BOLD tracking of acoustic features present in the clear-speech MFS representation.

In contrast, higher-order regions (STGa, STGp) maintained stable overall prediction accuracy across listening conditions. However, while core regions exhibited stable low-frequency preference without a significant interaction between degradation condition and frequency zone, higher-order regions displayed a robust frequency-by-condition interaction effect (Figure 7B; p<0.007). This dissociation demonstrates a fundamental functional division along the auditory hierarchy: core auditory areas enhance overall encoding accuracy for acoustically robust low-frequency cues under extreme degradation, whereas higher-order areas flexibly re-weight feature-specific tuning to much condition-specific attenuation without altering overall stimulus predictability (De Heer et al., 2017; Holdgraf et al., 2016).

Critically, the direction of cortical activity and behavioral comprehension performance diverged under degradation. While speech comprehension decreased by 65% from clear to severe degradation and subjective listening effort increased by 218%, HG encoding prediction accuracy increased by 23%, and cross-subject linear SVM decoding reached near-ceiling separability (95% in HG, 96.7% in STGp). This striking inverse relationship, in which the strongest BOLD feature tracking and population pattern separability coincide with the poorest behavioral comprehension, demonstrates that enhanced cortical feature tracking reflects compensatory perceptual effort and heightened envelope sensitivity rather than successful perceptual sentence parsing (Peelle, 2018; Pichora-Fuller et al., 2016).

### Hierarchical Dissociation Between Core and Higher-Order Temporal Regions

Naturalistic speech engages hierarchical auditory networks that progress from elementary spectrotemporal features in the core AC to complex acoustic-phonetic and contextual representations in higher-order temporal areas (de Heer et al., 2017; Mesgarani et al., 2014). The present results extend this hierarchical architecture by demonstrating that SHL induces a systematic, region-specific reorganization of spectrotemporal tuning rather than uniform attenuation. Specifically, because VWEMs were estimated using the same clear speech MFS across all listening conditions (Figure 3), differing only in applied spectral degradation, the observed shifts in VWSTRFs reflect active condition-dependent neural reorganization rather than passive differences in stimulus content.

Continuous naturalistic speech overcomes the ecological limitation of isolated synthetic stimuli (Shannon et al., 1995), capturing dynamic temporal features inherent to spoken language. This hierarchical division was corroborated by both encoding model parameter estimates and multivariate pattern decoders. While core regions (HG, PT) maintained stable low-frequency automatic gain control without a condition-by-frequency interaction, higher-order areas (STGa, STGp) exhibited a robust frequency-by-condition interaction effect (p<0.007). Remarkably, this nonprimary re-tuning was functionally validated by LOSO SVM decoding in STGp, restricting classification features to low-frequency temporal envelope channels yielded superior encoding accuracy (86.7±4.1%) compared to its full-spectrum model (83.3±4.4%).

More broadly, these findings align with predictive coding accounts of speech perception, in which sensory degradation triggers a dynamic reweighting of spectrotemporal representation through interaction between bottom-up sensory and top-down interpretive priors (Al-Zubaidi et al., 2022; Auksztulewicz & Friston, 2016; Cope et al., 2017; Holdgraf et al., 2016; Obleser & Weisz, 2012). While core AC executes sensory-driven gain amplification to preserve low-level acoustic fidelity, higher-order temporal regions adaptively reshape their respective filed profiles to extract viable acoustic-phonetic features and may incorporate top-down contextual structure to compensate for severe high-frequency attenuation (Chang et al., 2010; Mesgarani et al., 2014; Okada et al., 2010).

### Distinguishing Active Central Gain Control from Passive Acoustic Attenuation

A critical question is whether observed STRF coefficient shifts reflect active neurophysiological re-tuning or merely passive linear tracking of reduced high-frequency acoustic input power. Multiple lines of evidence confirm an active gain adaptation mechanism.

**1. Unattenuated Low-Frequency Input:** In the standard audiometric profiles (Bisgaard et al., 2010), the low-frequency acoustic band (100-1000 Hz) exhibits a flat audibility plateau (Figure 1; 35 dB HL in S2; 55 dB HL in N4) relative to the severe attenuation at higher frequencies (>4 kHz). Because encoding models were fit using standardized clear-speech predictors, a passive sensory filter would produce invariant low-frequency beta weights (Δβ≈0). Instead, we observed significant condition-dependent gain amplification (Δβ>0) and near-ceiling multivariate decoding accuracy (90%-95% across HG, PT and STGp), demonstrating central gain control.
**2. Standardized Predictor Space and Prediction Boost:** Because predictor metrics were standardized prior to ridge regression, estimating STRF weights index population neural gain per unit feature variance rather than raw acoustic amplitude. Furthermore, overall encoding prediction accuracy in core regions increased rather than declined under severe degradation (+23% in HG), ruling out passive sensory loss and confirming an active gain reorganization.

### Limitations and Future Directions

**1. Listener Cohort:** Our cohort comprised young adults with normal hearing. While simulated acoustic degradation models frequency-specific gain loss in sensorineural hearing impairment, it does not fully capture of chronic cochlear damage, such as reduced frequency selectivity, impaired temporal fine-structure processing, and long-term central auditory reorganization (Peelle & Wingfield, 2016). Future fMRI studies in hearing-impaired cohorts during naturalistic listening will validate the translational relevance of these gain adaptation patterns.
**2. Feature Model Dynamics:** Our VWEMs utilized MFS features, which approximate peripheral auditory filtering but omit non-linear cochlear mechanics or auditory nerve rate-level dynamics. Nevertheless, MFS features directly translate to clinical audiogram configurations.
**3. Future Extensions:** To isolate sensory gain adaptation under simulated hearing loss, our encoding models targeted low-level spectrotemporal properties (MFS). However, this naturalistic speech dataset provides an ideal foundation for future extensions using explicit computational linguistic representations (e.g., lexical embeddings, syntactic dependencies, and large language models) to delineate how acoustic degradation interacts with downstream language processing.

In conclusion, this study provides neurocomputational evidence that human auditory cortex dynamically reorganizes its spectrotemporal tuning during continuous naturalistic listening under simulated hearing loss. By combining voxel-wise encoding models with multivariate pattern classification, we demonstrate a functional division along the auditory hierarchy: core auditory areas (HG, PT) execute invariant, automatic gain amplification of low-frequency temporal envelope cues, whereas higher-order temporal regions (STGa, STGp) exhibit flexible, severity-dependent spectral re-tuning. Critically, the inverse relationship between heightened core neural tracking (+23%) and collapsing behavioral comprehension (-65%) establishes that enhanced cortical feature tracking reflects compensatory perceptual effort rather than successful semantic decoding.

## Acknowledgments

This work was supported by the Cluster of Excellence Hearing4all, funded by the Deutsche Forschungsgemeinschaft (DFG, German Research Foundation) under Germany’s Excellence Strategy (EXC2177/1, Project ID 390895286), and by the Neuroimaging Unit of the Carl von Ossietzky Universität Oldenburg, funded by a DFG grant (3T MRI INST 184/152-1 FUGG). The multiband EPI sequence (CMRR MB-EPI) was kindly provided by the Center for Magnetic Resonance Research (CMRR), University of Minnesota. The authors used Google’s Gemini Notebook (NotebookLM) solely to improve sentence clarity and grammar editing during manuscript preparation and took full responsibility for the final text. We thank Dr. Tina Schmitt for her technical support with the MRI setup; Volkan Elis, Katharina Grote, and Gülsen Yanc for data collection assistance; Leo Michalke for software development support; and all participants for their time and commitment to the study.

## Contributions

A.A.-Z. and J.W.R. designed research; A.A.-Z. performed research; A.A.-Z. and J.W.R. analytic tools; A.A.-Z. analyzed data; A.A.-Z. wrote the first draft of the paper; A.A.-Z. and J.W.R. edited the paper; A.A.-Z. and J.W.R. wrote the paper. All authors contributed to the article and approved the submitted version.

